# Endotoxemia and malaria in pregnancy elicit distinct histopathological and inflammatory cell responses in the mouse placenta

**DOI:** 10.64898/2026.12.28.777172

**Authors:** Bruno G. Anjos, Klaus N. Fontes, Nycolle I.S. Souza, Douglas S. Braga, Cherley B.V. Andrade, Ana A.S. Pinheiro, Tania M. Ortiga-Carvalho, Enrrico Bloise

## Abstract

Placental histopathological responses to maternal endotoxemia and malaria in pregnancy (MiP) remain incompletely characterized. We compared placental responses to LPS-induced endotoxemia and Plasmodium berghei ANKA (PBA) infection in C57BL/6 mice. Dams received vehicle, LPS (150 µg/kg; gestational day [GD] 18.5), or PBA-infected erythrocytes (5×10^5^; GD13.5) (n=10/group). Placentas were collected at GD18.5 and assessed by morphometry, histopathology, immunohistochemistry, and Picrosirius Red staining. LPS reduced the volumetric proportion (VP) of interhemal membrane (IHM) cytoplasm and increased sinus space VP (P<0.05). IHM nuclear VP decreased in female placentas (experimental group × sex interaction, P<0.05). MiP reduced total placental and labyrinth zone (Lz) areas, increased fetal blood vessel VP in the Lz, and increased spongiotrophoblast nuclear VP in the junctional zone (Jz; P<0.01). Both treatments increased neutrophil (Ly6G^+^) and antigen-presenting cell (MHC II^+^) densities in the Lz (P<0.01). In the Jz, both increased neutrophil densities, more markedly after LPS, whereas MHC II^+^ cell density increased only after MiP (P<0.05). Necrosis occurred in all groups, while tissue disorganization was confined to the Lz of LPS and MiP placentas and was more frequent in females. MiP also increased decidual collagen staining intensity (P<0.05), denoting local fibrosis. Overall placental profiles differed among experimental groups (PERMANOVA, R^2^=0.142, P=0.001), but not according to fetal sex or the interaction between experimental group and fetal sex. LPS increased maternal blood spaces and neutrophil and antigen-presenting cell infiltration, without altering placental zonal areas. Whereas, MiP reduced labyrinthine size, affected vascular and endocrine compartments, increased decidual fibrotic remodeling, and elicited marked immune-cell responses.

## Introduction

Infections in pregnancy are associated with miscarriage, stillbirth, fetal growth restriction, preterm birth and neurodevelopmental disorders ^1–4^. The severity of these outcomes depends not only on the infectious agent but also on gestational age and on the intensity and duration of the inflammatory response at the maternal-fetal interface ^4^. The placenta plays a central role in the exchange of gases, nutrients, and metabolites between mother and fetus while also performing endocrine, immunological and barrier functions ^5^. Inflammation during pregnancy can therefore, compromise placental homeostasis and function, and in turn the intrauterine environment and fetal development ^4,6^.

In women, intrauterine infection and inflammation may manifest as chorioamnionitis, affecting the chorion and amnion and potentially the decidua and umbilical cord ^7^. Histologically, this condition is primarily characterized by neutrophilic infiltration of the fetal membranes, which, at more advanced stages, may extend to the umbilical cord, resulting in funisitis and indicating the establishment of a fetal inflammatory responses ^8,9^. These processes involve the release of pro-inflammatory cytokines and chemokines, local immune-cell infiltration, and activation of pathways associated with the onset of preterm labor ^8–11^.

Murine models provide a valuable experimental approach to investigate how different infectious insults affect the maternal-fetal interface. Although structural differences exist between human and murine placentas, both exhibit a hemochorial organization ^12^. Consequently, the murine placenta is widely used to investigate placental responses to different experimental challenges ^13^. In this context, inflammation affecting placental tissue can be generally referred to as placentitis, involving inflammatory and structural alterations in diverse placental compartments ^14,15^. Pathological alterations in the murine placenta include vascular impairment, inflammatory cell recruitment, necrosis, and remodeling of placental architecture ^14–17^. In addition, thrombosis, vascular congestion, hemorrhage, and disruption of blood spaces and extracellular matrix remodeling have also been described, particularly in regions involved in maternal-fetal exchange ^13–16^.

Among the models used to investigate placental inflammation, lipopolysaccharide (LPS)-induced endotoxemia reproduces key aspects of the inflammatory response triggered by Gram-negative bacteria, which are among the pathogens most frequently involved in chorioamnionitis. Recognition of LPS by Toll-like receptor (TLR)-4 activates the establishment of a pro-inflammatory microenvironment at placenta ^18–20^. In contrast, models of malaria in pregnancy (MiP) induced by *Plasmodium berghei* ANKA (PBA) infection exhibit placental accumulation of infected erythrocytes and a persistent inflammatory response associated with vascular and structural alterations and diverse pregnancy outcomes such as fetal growth restriction and preterm birth ^6,13,21,22^, which is consistent with the MiP pathogenesis in humans. Despite this evidence, an integrated characterization of the placentitis phenotypes induced by these two different insults, encompassing morphometric, histopathological and immunological alterations, as well as extracellular matrix adaptations in the murine placenta, remains limited.

We hypothesized that LPS-induced endotoxemia and MiP produce distinct morphological and inflammatory phenotypes, differing in the depth of tissue involvement and in the placental compartments affected. This study aimed to characterize the placental alterations induced by these models during pregnancy. We further asked whether fetal sex modifies these responses.

## Results

### MiP reduces total placental and labyrinth zone area independently of fetal sex

Two-way ANOVA revealed a main effect of condition on total placental area (p=0.0019) and Lz area (p=0.0011). In the post hoc analysis, MiP reduced total placental area compared to control (p=0.0014; Figure 1A,B). Lz area was similarly reduced in the MiP group compared to control (p=0.0017) and LPS (p=0.0095) (Figure 1A,C), whereas Jz area did not differ among groups (Figure 1A,D). Fetal sex had no effect for any measurement undertaken. Gestational and fetal biometric data of these cohorts have been previously demonstrated in another study from our group ^23^.

**Figure 1.**
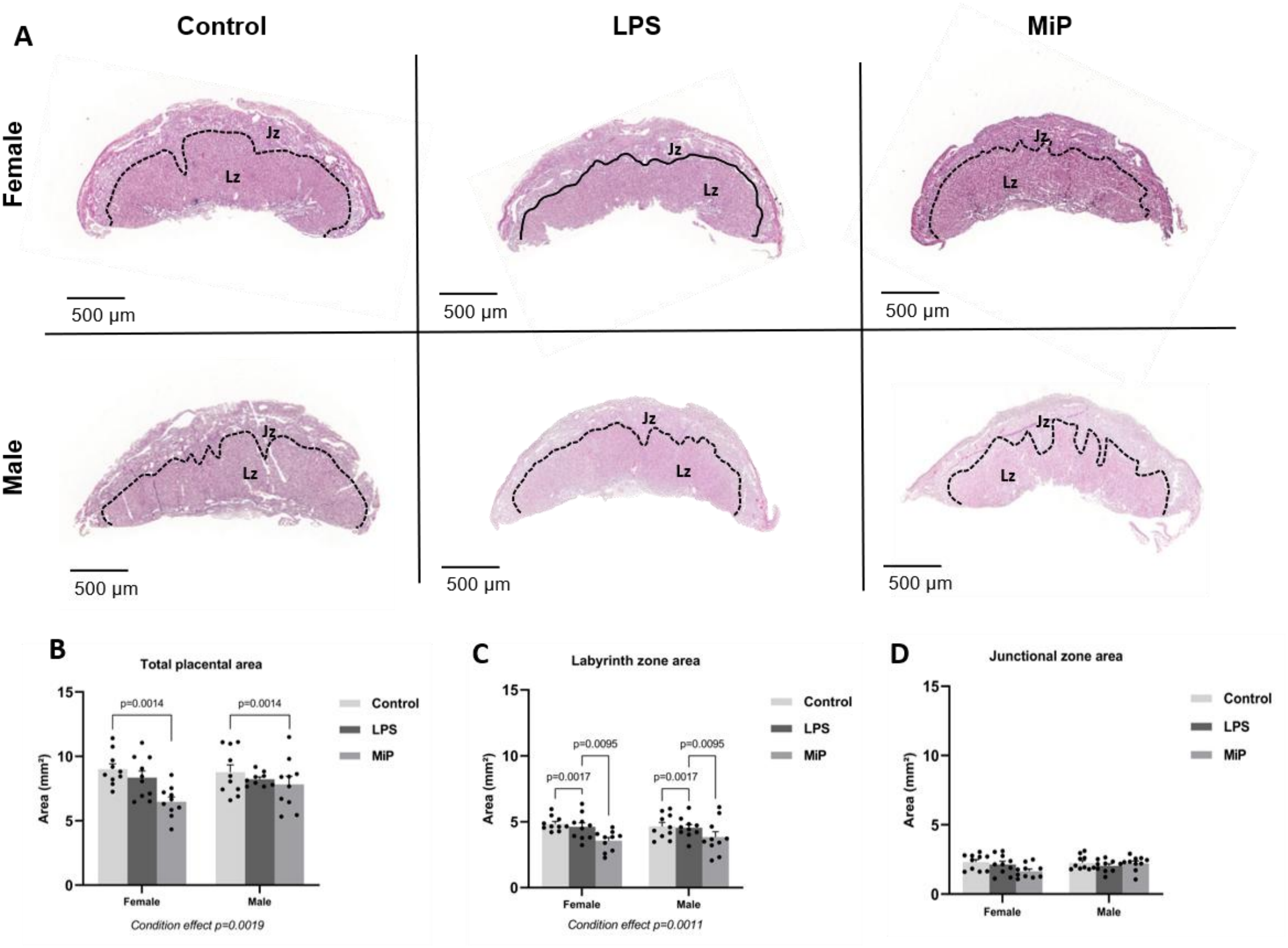
MiP reduces total placental and Lz areas regardless of fetal sex. **(A)** Representative photomicrographs of placentas by fetal sex and experimental condition. **(B–D)** Quantification of total placental area **(B)**, Lz **(C)**, and Jz areas **(D)**. n=10 per group, except in (B) where after outlier removal resulted in n=8 control female placentas and n=7 control male placentas; LPS females and males, n =9; MiP males, n=9; and in (D): control females, n=9. Thus, the “ n” corresponds to the number of placentas included after outlier exclusion. Data were analyzed by two-way ANOVA (fetal sex × experimental condition) followed by Tukey’s test (sexes combined) and are presented as mean ± standard error of the mean (SEM). The p values below the graphs refer to significant effects in the two-way ANOVA. The p values above the graphs refer to Tukey’s post hoc comparisons between experimental conditions, performed with placentas from female and male fetuses combined, since no interaction was detected; analyses were not performed separately for each sex. Statistically significant differences are indicated in the graphs (p<0.05). Jz, junctional zone; Lz, labyrinth zone.

### LPS and MiP distinctly alter the volumetric proportions of placental histological components

In the Lz, two-way ANOVA revealed a main effect of condition on the VP of IHM cytoplasm (p=0.0122), sinus space (p<0.0001), and fetal blood vessels (p<0.0001). In the post hoc analysis, LPS reduced the VP of the IHM cytoplasm compared to control (p=0.0123; Figure 2A,B) and increased the VP of the sinus space compared to control (p=0.0005) and MiP (p<0.0001) groups (Figure 2A,D). In contrast, MiP increased the VP of fetal blood vessels compared to control (p<0.0001) and LPS (p=0.0041) groups (Figure 2A,E). A significant condition *vs*. sex interaction was detected for the VP of IHM nuclei (p=0.0171). In placentas from female fetuses, the VP was lower in the LPS group than in the control (p=0.0008) and MiP (p=0.0438) groups, whereas no differences among conditions were observed in males. Additionally, placentas from control females had a higher IHM nuclei VP than control males (p=0.0333; Figure 2A,C). In the Jz, only the VP of spongiotrophoblast nuclei changed (main effect of condition, p<0.0001), being higher in MiP than control and LPS groups (both p=0.0002; Figure 2F,J). The VP of glycogen cell cytoplasm and nuclei, spongiotrophoblast cytoplasm, and sinus spaces did not differ among groups (Figure 2F,G–I, K). Fetal sex had no effect on any other component.

**Figure 2.**
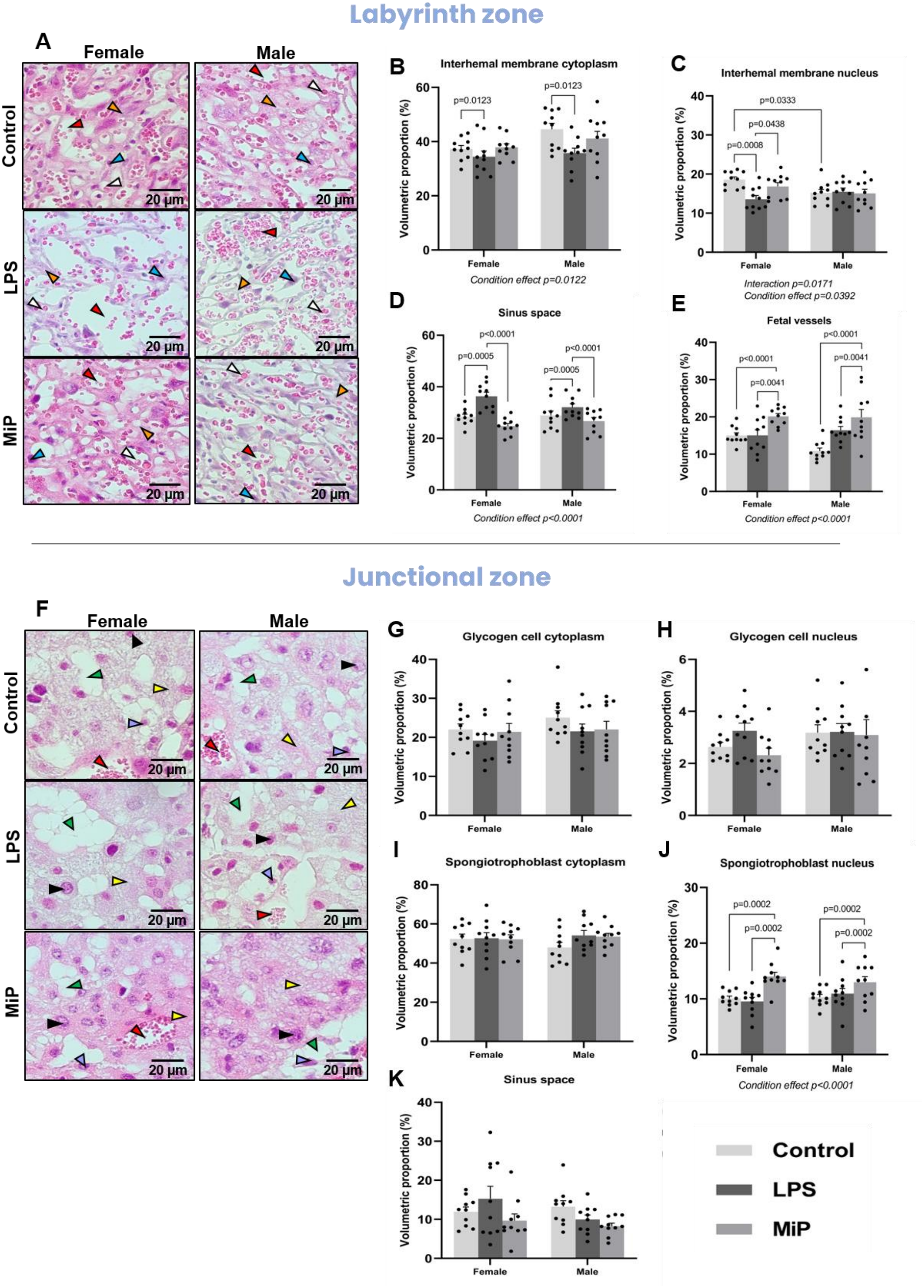
LPS and MiP distinctly modulate the VP of histological components in the Lz and Jz of the murine placenta. **(A)** Representative photomicrographs of the Lz by fetal sex and experimental condition. **(B–E)** VP of IHM cytoplasm **(B)** and nuclei **(C)**, sinus spaces **(D)**, and fetal blood vessels **(E). (F)** Representative photomicrographs of the Jz by fetal sex and experimental condition. **(G–K)** VP of glycogen cell cytoplasm **(G)** and nuclei **(H)**, spongiotrophoblast cytoplasm **(I)** and nuclei **(J)**, and sinus spaces **(K)**. n=10 per group, except in (B): control females and males, n=9; and in (I): control and MiP females and males, n=9, and LPS females and males, n=8. The n corresponds to the number of placentas included after outlier exclusion. Data were analyzed by two-way ANOVA (fetal sex × experimental condition) and are presented as mean ± standard error of the mean (SEM). The p values below the graphs refer to significant effects in the two-way ANOVA. In the graphs without a significant interaction, the p values above the graphs refer to Tukey’s post hoc comparisons between experimental conditions, performed with placentas from female and male fetuses combined; analyses were not performed separately for each sex. In (C), where a significant interaction was detected, the brackets and p values refer to Sidak’s post hoc comparisons between experimental conditions within each sex and between sexes within each condition. Statistically significant differences are indicated in the graphs (p<0.05). Arrows: orange, IHM cytoplasm; blue, IHM nucleus; white, fetal blood vessel ; red, sinus space; green, glycogen cell cytoplasm; lilac, glycogen cell nucleus; yellow, spongiotrophoblast cytoplasm; black, spongiotrophoblast nucleus. Magnification: 20×.

### LPS and MiP distinctly increase neutrophil density and distribution within specific placental compartments

Two-way ANOVA revealed a main effect of condition on Ly6G ^+^ cell density in both the Lz and the Jz (both p<0.0001). In the post hoc analysis, Ly6G ^+^ cell density was higher in the Lz following both LPS and MiP exposure compared to control (both p<0.001, Figure 3A,C). In the Jz, Ly6G ^+^ cell density was also higher in the LPS (p<0.0001) and MiP (p=0.0098) than in control, and higher in the LPS group than MiP (p=0.0202) (Figure 3D,F). Fetal sex had no effect on Ly6G ^+^ cell density in either zone.

**Figure 3.**
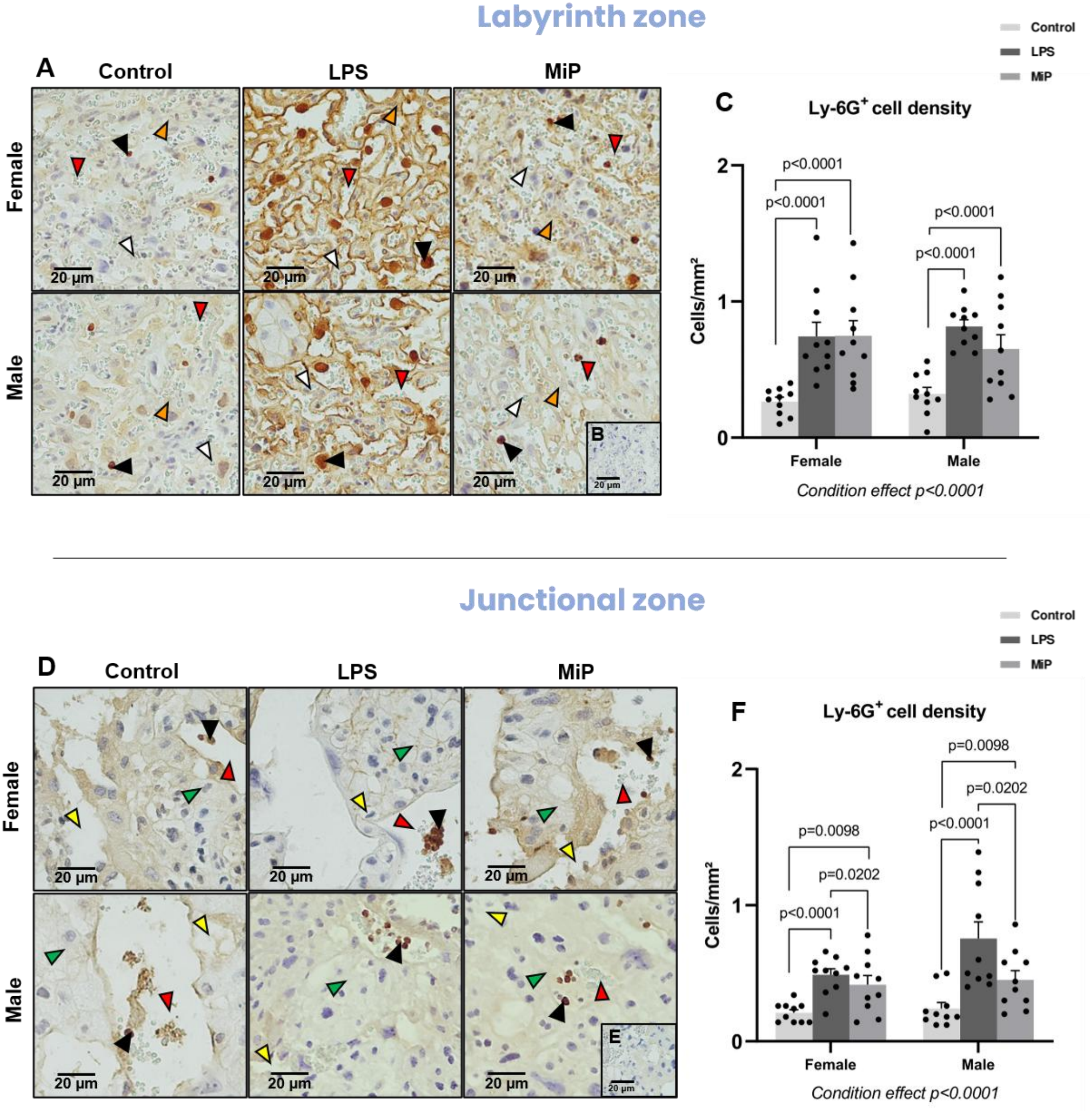
MiP and LPS-induced endotoxemia increase neutrophil density in the Lz and Jz. **(A)** Representative photomicrographs of Ly6G immunostaining in the Lz by fetal sex and experimental condition. **(B)** Negative control for immunostaining in the Lz. **(C)** Quantification of Ly6G^+^ cell density in the Lz. **(D)** Representative photomicrographs of Ly6G immunostaining in the Jz by fetal sex and experimental condition. **(E)** Negative control for immunostaining in the Jz. **(F)** Quantification of Ly6G^+^ cell density in the Jz. n=10 per group. The n corresponds to the number of placentas included after outlier exclusion. Data were analyzed by two-way ANOVA (fetal sex × experimental condition) followed by Tukey’s test (sexes combined) and are presented as mean ± standard error of the mean (SEM). The p values below the graphs refer to significant effects in the two-way ANOVA. The p values above the graphs refer to Tukey’s post hoc comparisons between experimental conditions, performed with placentas from female and male fetuses combined, since no interaction was detected; analyses were not performed separately for each sex. Statistically significant differences are indicated in the graphs (p<0.05). Arrows: orange, IHM; white, fetal blood vessel; red, sinus space; yellow, glycogen cells; green, spongiotrophoblast; black, Ly6G^+^ cells. Magnification: 20×.

The distribution of Ly6G ^+^ cells across placental compartments also differed among groups (Table 1). Two-way ANOVA revealed a main effect of condition on the proportion of Ly6G ^+^ cells in the Lz, in the sinus space (p=0.0496), IHM (p=0.0035), and fetal vessels (p<0.0001), and in the Jz, in sinus space (p<0.0001). In the post hoc analysis, in the Lz, LPS increased the proportion of Ly6G ^+^ cells in the IHM compared with the control (p=0.0098) and MiP (p=0.0087) groups, and in sinus spaces compared to MiP (p=0.0391) but not the control group. In fetal blood vessels, this proportion was lower in the LPS (p=0.0286) and MiP (p<0.0001) groups than in the control group, and lower in the MiP group than in the LPS group (p=0.0103). In the Jz, the proportion of Ly6G^+^ cells in sinus spaces were higher in the LPS group than in the control (p=0.0156) and MiP (p<0.0001) groups, which did not differ from each other, whereas the proportion in the tissue parenchyma was unchanged. These effects were independent of fetal sex.

**Table 1.** MiP and LPS-induced endotoxemia promote differential redistribution of neutrophils across the histological compartments of the Lz and Jz. Percentage of Ly6G^+^ cells in the sinus space, interhemal membrane (IHM), and fetal vessels of the Lz, and in the sinus space and tissue parenchyma of the Jz. n=10 per group. The n corresponds to the number of placentas included after outlier exclusion. Data were analyzed by two-way ANOVA (fetal sex × experimental condition) followed by Tukey’s test (sexes combined) and are presented as mean ± standard error of the mean (SEM). Within each placental compartment (row), different letters indicate statistically significant differences among experimental conditions, and conditions sharing a letter do not differ (p<0.05). Since no interaction was detected, comparisons were performed with placentas from female and male fetuses combined, and the same letters are therefore shown for both sexes. Analyses were not performed separately for each sex. IHM, interhemal membrane; Jz, junctional zone; Lz, labyrinth zone.

| Zone | Histological compartment | Female |  |  | Male |  |  |
|  |  | Control | LPS | MiP | Control | LPS | MiP |
|---|---|---|---|---|---|---|---|
| Lz | Sinus space (%) | 41.2 ± 6.9<sup>ab</sup> | 46.9 ± 2.2<sup>a</sup> | 36.5 ± 4.4<sup>b</sup> | 41.1 ± 4.5<sup>ab</sup> | 44.2 ± 3.0<sup>a</sup> | 36.1 ± 4.9<sup>b</sup> |
|  | Interhemal membrane (%) | 32.2 ± 5.6<sup>a</sup> | 46.4 ± 2.0<sup>b</sup> | 33.1 ± 4.7<sup>a</sup> | 34.4 ± 4.9<sup>a</sup> | 46.1 ± 2.9<sup>b</sup> | 33.1 ± 4.1<sup>a</sup> |
|  | Fetal vessel (%) | 12.6 ± 2.6<sup>a</sup> | 6.7 ± 0.9<sup>b</sup> | 4.4 ± 0.8<sup>c</sup> | 10.5 ± 2.6<sup>a</sup> | 9.7 ± 0.9<sup>b</sup> | 4.8 ± 0.9<sup>c</sup> |
| Jz | Sinus space (%) | 51.1 ± 6.3<sup>a</sup> | 59.2 ± 6.2<sup>b</sup> | 34.3 ± 4.6<sup>a</sup> | 48.7 ± 6.0<sup>a</sup> | 73.1 ± 5.2<sup>b</sup> | 34.5 ± 5.3<sup>a</sup> |
|  | Tissue parenchyma (%) | 30.9 ± 4.5<sup>a</sup> | 40.8 ± 6.2<sup>a</sup> | 35.7 ± 6.8<sup>a</sup> | 39.3 ± 3.5<sup>a</sup> | 26.9 ± 5.2<sup>a</sup> | 37.4 ± 5.5<sup>a</sup> |

### LPS and MiP increase the density of MHC class II-positive cells and alter their distribution across placental compartments

Two-way ANOVA shown a main effect of condition on MHC II ^+^ cell density in both the Lz and the Jz (both p<0.0001). In the post hoc analysis, MHC II ^+^ cell density was higher in the Lz of both the LPS (p=0.0048) and MiP (p<0.001) groups than in the control, and higher in the MiP group than in the LPS group (p=0.0311) (Figure 4A,C). In the Jz, density was higher in the MiP group than in the control and LPS groups (p<0.001), which did not differ from each other (Figure 4D, F). Fetal sex had no effect on MHC II ^+^ cell density in either zone.

**Figure 4.**
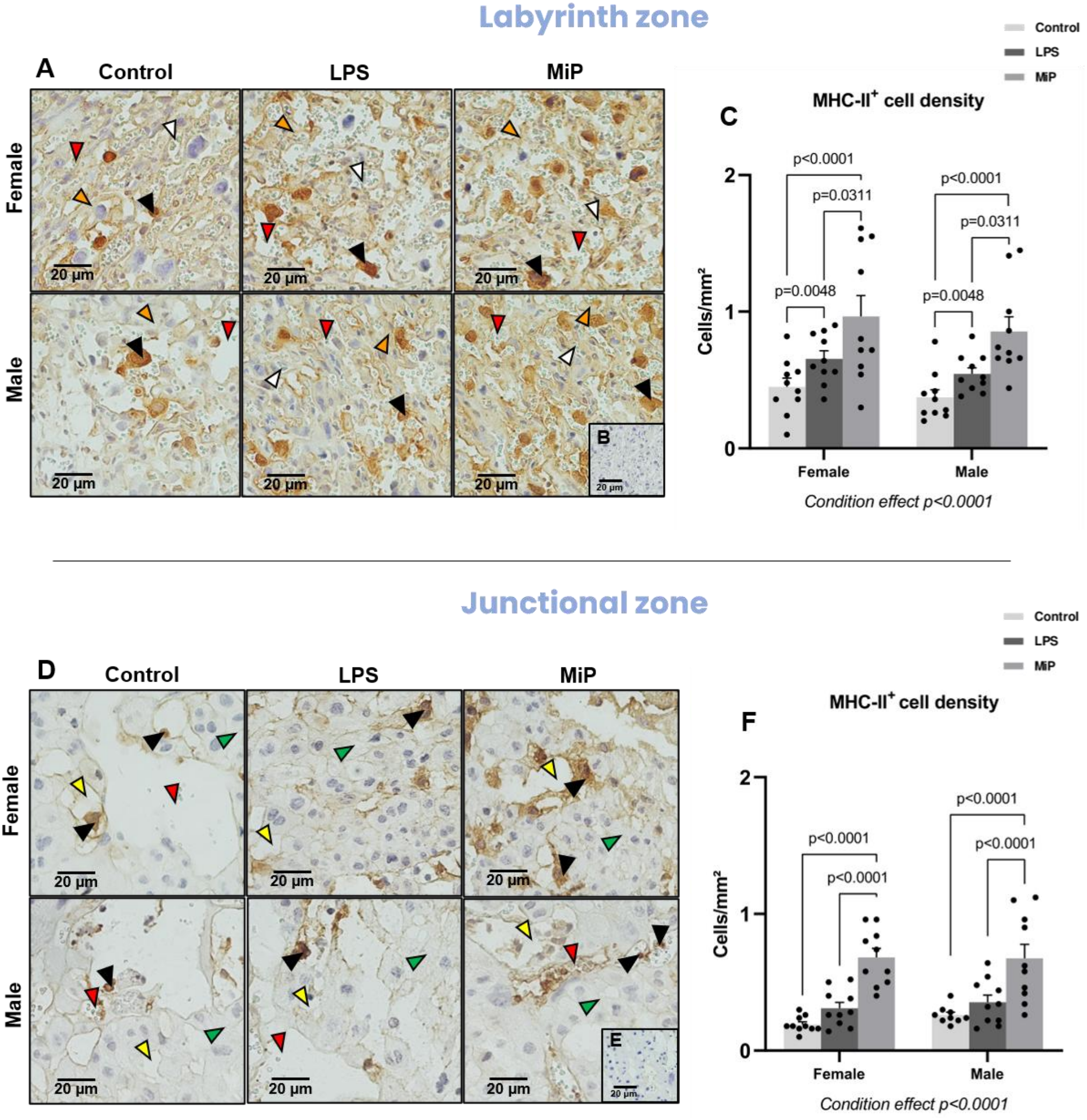
MiP and LPS-induced endotoxemia increase MHC II^+^ cell density in the Lz and Jz. **(A)** Representative photomicrographs of MHC II immunostaining in the Lz by fetal sex and experimental condition. **(B)** Negative control for immunostaining in the Lz. **(C)** Quantification of MHC II^+^ cell density in the Lz. **(D)** Representative photomicrographs of MHC II immunostaining in the Jz by fetal sex and experimental condition. **(E)** Negative control for immunostaining in the Jz. **(F)** Quantification of MHC II^+^ cell density in the Jz. n=10 per group, except in (C): MiP females, n=7; MiP males, n=8; and in (F): control males, n=9. The n corresponds to the number of placentas included after outlier exclusion. Data were analyzed by two-way ANOVA (fetal sex × experimental condition) followed by Tukey’s test (sexes combined) and are presented as mean ± standard error of the mean (SEM). The p values below the graphs refer to significant effects in the two-way ANOVA. The p values above the graphs refer to Tukey’s post hoc comparisons between experimental conditions, performed with placentas from female and male fetuses combined, since no interaction was detected; analyses were not performed separately for each sex. Statistically significant differences are indicated in the graphs (p<0.05). Arrows: orange, IHM; white, fetal blood vessel; red, sinus space; yellow, glycogen cells; green, spongiotrophoblast; black, MHC II^+^ cells. Magnification: 20×.

The distribution of MHC II ^+^ cells across placental compartments also differed among groups (Table 2). Two-way ANOVA demonstrated a main effect of condition on the proportion of MHC II ^+^ cells in the Lz, in the sinus space (p=0.0097), IHM (p=0.0249), and fetal blood vessels (p<0.0001). In the post hoc analysis, in the Lz, the proportion of MHC II ^+^ cells in the sinus space was higher in the LPS group than in the control (p=0.0225) and MiP (p=0.0206), whereas in the IHM it was lower in the MiP group than in the control group (p=0.0261). In fetal blood vessels, this proportion was lower in the LPS (p=0.0119) and MiP (p<0.0001) groups than in the control, and lower in the MiP group than in the LPS group (p<0.0001). In the Jz, the proportion of MHC II ^+^ cells in the sinus space depended on fetal sex (condition × sex interaction, p=0.0003; condition effect, p=0.0004). In females, it was lower in the MiP group than in the control group (p=0.0019), whereas in males it was higher in the LPS group than control (p=0.0002) and MiP (p=0.0004) groups. Within the control group, females had a higher proportion than males (p=0.0074), while the opposite occurred in the LPS group (p=0.0167). The proportion in the tissue parenchyma was unchanged. Fetal sex did not influence any of the other proportions.

**Table 2.** MiP and LPS promote differential redistribution of APCs across the histological compartments of the Lz and Jz. Percentage of MHC II^+^ cells in the sinus space, IHM, and fetal vessels of the Lz, and in the sinus space and tissue parenchyma of the Jz. n=10 per group. The n corresponds to the number of placentas included after outlier exclusion. Data were analyzed by two-way ANOVA (fetal sex × experimental condition) and are presented as mean ± standard error of the mean (SEM). Where no interaction was detected, Tukey’s post hoc test was applied to compare experimental conditions with placentas from female and male fetuses combined; different letters indicate statistically significant differences among experimental conditions, and the same letters are shown for both sexes (p<0.05). In the sinus space of the Jz, where a significant interaction was detected, Sidak’s post hoc test was applied: different letters indicate statistically significant differences among experimental conditions within the same sex, and * indicates differences between sexes within the same condition (p<0.05). APCs, antigen-presenting cells; IHM, interhemal membrane; Jz, junctional zone; Lz, labyrinth zone.

| Zone | Histological compartment | Female |  |  | Male |  |  |
|  |  | Control | LPS | MiP | Control | LPS | MiP |
|---|---|---|---|---|---|---|---|
| Lz | Sinus space (%) | 38.6 ± 3.2<sup>a</sup> | 48.1 ± 3.7<sup>b</sup> | 33.7 ± 4.0<sup>a</sup> | 30.7 ± 6.5<sup>a</sup> | 45.9 ± 4.8<sup>b</sup> | 35.2 ± 4.2<sup>a</sup> |
|  | Interhemal membrane (%) | 45.6 ± 4.6<sup>a</sup> | 44.5 ± 3.5<sup>ab</sup> | 34.6 ± 5.1<sup>b</sup> | 51.4 ± 6.7<sup>a</sup> | 46.5 ± 4.7<sup>ab</sup> | 35.3 ± 5.1<sup>b</sup> |
|  | Fetal vessel (%) | 9.9 ± 2.1<sup>a</sup> | 7.4 ± 1.1<sup>b</sup> | 3.7 ± 0.7<sup>c</sup> | 11.9 ± 2.2<sup>a</sup> | 7.6 ± 1.0<sup>b</sup> | 3.5 ± 0.4<sup>c</sup> |
| Jz | Sinus space (%) | 59.7 ± 2.0<sup>a</sup>* | 46.5 ± 4.9<sup>ab</sup>* | 33.8 ± 6.3<sup>b</sup> | 37.0 ± 3.9<sup>a</sup>* | 66.0 ± 4.8<sup>b</sup>* | 38.4 ± 5.2<sup>a</sup> |
|  | Tissue parenchyma (%) | 35.1 ± 5.9<sup>a</sup> | 47.5 ± 5.5<sup>a</sup> | 38.2 ± 6.5<sup>a</sup> | 51.1 ± 6.7<sup>a</sup> | 34.0 ± 4.8<sup>a</sup> | 37.6 ± 6.1<sup>a</sup> |

### LPS and MiP induced distinct patterns of placental histopathological lesions

Histopathological evaluation identified fibrinoid deposition, tissue disorganization, vascular ectasia, hemorrhage, hyperemia, mineralization, necrosis, and thrombosis, with distribution varying across placental regions and experimental conditions (Figure 5). In the decidua, necrosis predominated and occurred in all groups, most frequently in the control group, whereas fibrinoid deposition, hyperemia, and thrombosis were occasional. In the Jz, necrosis was also present in all groups, along with vascular alterations of variable frequency (ectasia, hemorrhage, and hyperemia) and occasional mineralization, thrombosis, and fibrinoid deposition.

**Figure 5.**
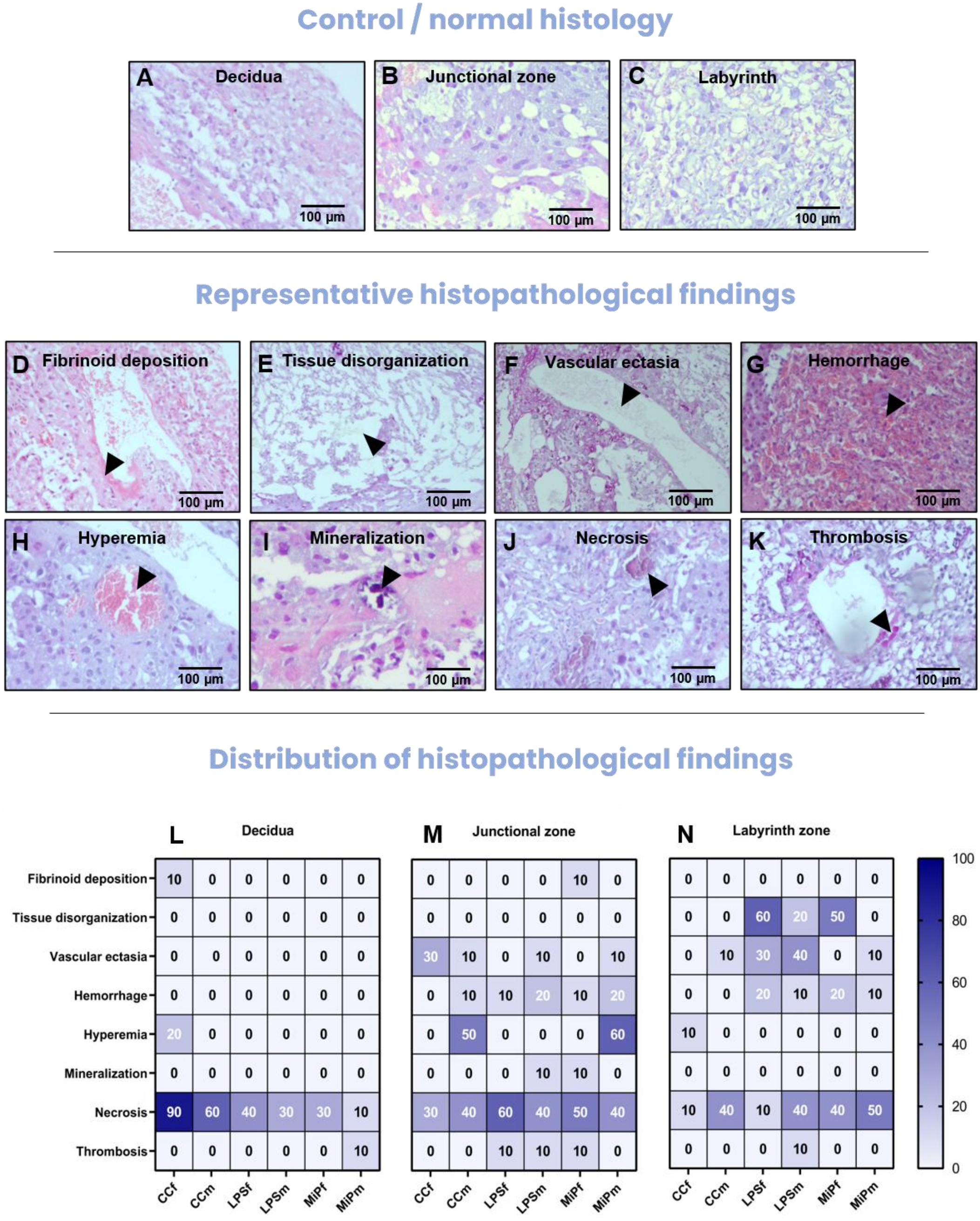
MiP and LPS-induced endotoxemia are associated with histopathological lesions in different placental regions. (A–C) Representative photomicrographs of the Dec, Jz, and Lz of the control group, respectively. **(D–K)** Representative photomicrographs of the main histopathological lesions identified: **(D**) focal fibrinoid deposition in the Dec of a MiPf placenta; **(E)** coalescent tissue disorganization in the Lz of an LPSf placenta; **(F)** multifocal vascular ectasia in the Jz of an LPSm placenta; **(G)** diffuse hemorrhage in the Lz of a MiPf placenta; **(H)** focal hyperemia in a sinus space of a MiPm placenta; **(I)** focal mineralization in spongiotrophoblast cells of the Jz of a MiPf placenta; **(J)** multifocal necrosis in the Lz of a MiPm placenta; and **(K)** focal thrombosis in the Lz of an LPSm placenta. Arrowheads indicate the respective lesions. **(L–N)** Heatmaps showing the frequency (%) of histopathological alterations in the Dec **(L)**, Jz **(M)**, and Lz **(N)** by fetal sex and experimental condition. Color intensity represents increasing frequency, as indicated by the scale. Staining: H&E. Magnification: 20×. Dec, decidua; Jz, junctional zone; Lz, labyrinth zone; CCf, female control; CCm, male control; LPSf, LPS female; LPSm, LPS male; MiPf, MiP female; MiPm, MiP male.

The Lz showed the greatest diversity of alterations among groups. Tissue disorganization occurred exclusively in the LPS and MiP groups and was more frequent in placentas from female fetuses, while vascular ectasia, hemorrhage, and necrosis were observed with variable distribution across experimental conditions. Apart from tissue disorganization, no consistent pattern according to fetal sex was identified. Picrosirius Red staining showed no differences in staining area among groups. However, two-way ANOVA revealed a main effect of condition on staining intensity in the decidua (p=0.0145); in the post hoc analysis, intensity was higher in the MiP group than in the control (p=0.0488) and LPS (p=0.0199) groups, independently of fetal sex (Supplementary Figure S1; Supplementary Table S1).

### MiP drives a distinct placental phenotype

PCA was performed to assess patterns of placental sample clustering according to experimental condition and fetal sex. The first two principal components explained 27.0% of the total variance (PC1, 13.8%; PC2, 13.2%). Samples from the MiP group were more dispersed and displaced relative to those from the control and LPS groups, which overlapped substantially. Placentas from female and male fetuses overlapped within each experimental condition, with no separation by fetal sex (Figure 6).

**Figure 6.**
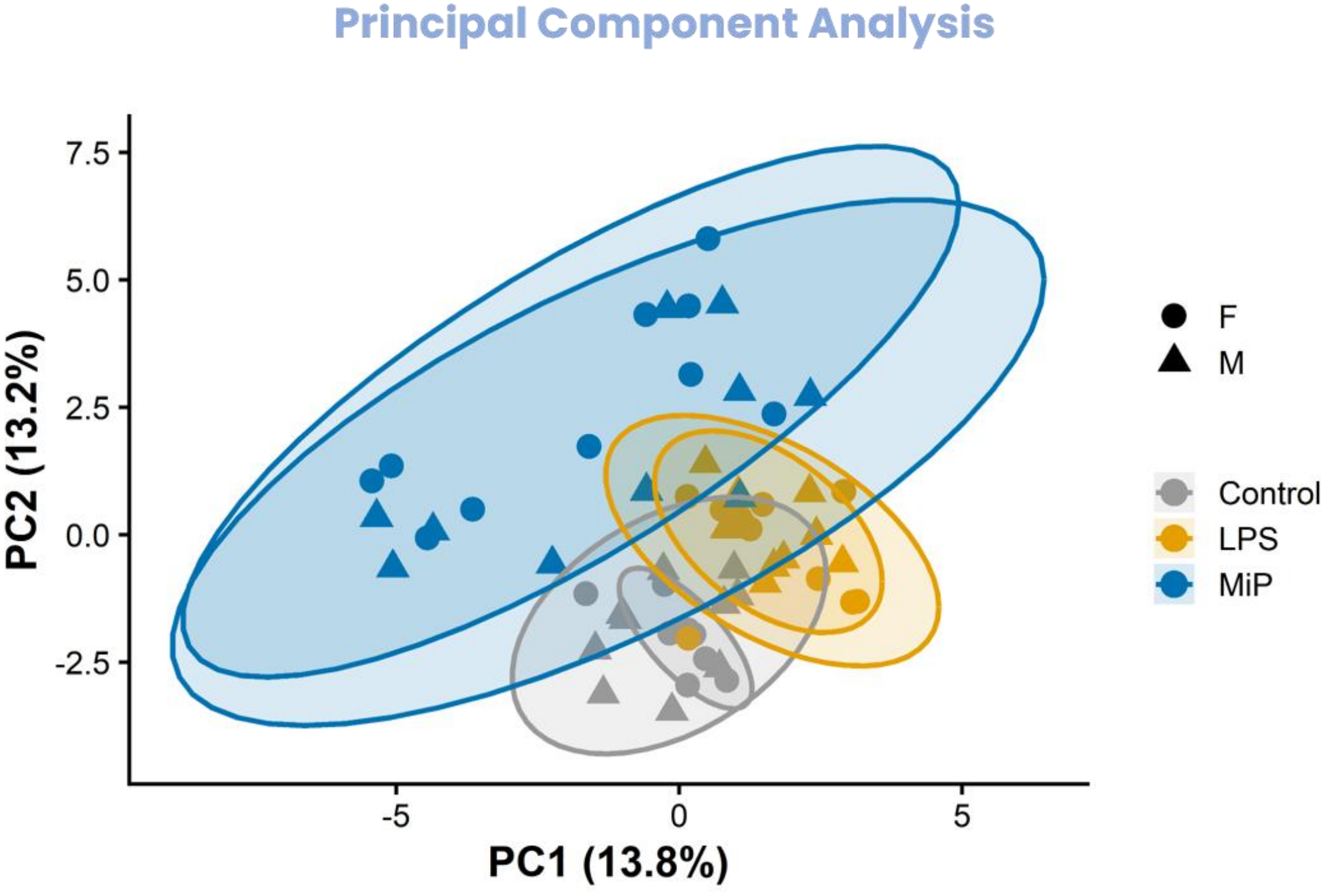
PCA revealed distinct multivariate placental profiles among the experimental groups. Distribution plot of samples from the control, LPS, and MiP groups obtained by principal component analysis (PCA) using all quantitative and semiquantitative variables from the morphometric, VP, IHC, and Picrosirius Red staining analyses. Colors represent experimental groups (gray, control; orange, LPS; blue, MiP). Symbols represent fetal sex (● female; ▴male). Ellipses indicate group dispersion. Axes correspond to the first two principal components, which explain 13.8% (PC1) and 13.2% (PC2) of the total variance. n=10 per group.

PERMANOVA was used to evaluate the effects of experimental condition and fetal sex on the overall placental profile. PERMANOVA showed a significant effect of experimental condition on the multivariate placental profile (R^2^=0.142; p=0.001). Neither fetal sex (R^2^=0.010; p=0.699) nor its interaction with condition (R^2^=0.050; p=0.060) was significant (Table 3).

**Table 3.** PERMANOVA of the placental profile by experimental condition, fetal sex, and their interaction. PERMANOVA was performed using a matrix of all quantitative and semiquantitative placental variables (area, VP, IHC, and Picrosirius Red analysis), with Euclidean distance and 999 permutations. Experimental condition had a significant effect on the multivariate placental profile (p=0.001), whereas fetal sex (p=0.699) and the interaction between condition and sex (p=0.060) did not. R^2^, proportion of total variability explained by each factor; p, significance value obtained by permutation. Significant values are indicated by * (p<0.05).

| **Factor** | **R<sup>2</sup>** | **p** |
|---|---|---|
| Condition | 0.142 | 0.001* |
| Sex | 0.010 | 0.699 |
| Condition X Sex | 0.050 | 0.060 |

## Discussion

LPS and MiP elicited distinct placental responses, differing in intensity, distribution, and the extent of histological alterations, demonstrating differences in the patterns of placental tissue injury. LPS induced an ultra-acute inflammatory response (after 4h), with innate immune activation but no detectable change in placental or zonal areas and no increase in Lz necrosis. In contrast, MiP sustained the inflammatory stimulus over 5 days and was associated with more pronounced structural alterations, particularly in the Lz, the exchange zone of the placenta.

LPS did not alter total placental, Lz, or Jz areas, which may be related to the short four-hour interval between LPS administration and euthanasia. This interval may favor acute inflammatory changes, such as the rapid expression of pro-inflammatory markers, including tumor necrosis factor (TNF) and interleukin (IL)-1β^24–26^; as well as *Cxcl1*, and *Ccl2* ^23^, before histological remodeling becomes detectable. In contrast, MiP reduced total placental and Lz areas, while Jz area remained unchanged. These changes may reflect the progression of infection, with sequestration of parasitized erythrocytes, inflammation, and tissue remodeling contributing to the impairment of placental histological integrity^6,13,27^.

The different responses of the Lz and Jz may also reflect their distinct functional roles: the Lz, as the main site of maternal-fetal exchange, is more exposed to hemodynamic and inflammatory changes ^6,28^, whereas the Jz, which plays a more significant endocrine and metabolic role, may be less susceptible to the direct effects of parasite sequestration and vascular alterations ^13,21,28,29^. Because the Lz mediates maternal-fetal exchange, its reduction may potentially compromise exchange efficiency and contribute to adverse outcomes of MiP, including fetal growth restriction ^6,13,28,30^. In line with this possibility, our previous study using the same MiP model, but in a different cohort, reported reduced fetal weight and fetal-to-placental weight ratio, an index of placental efficiency ^6^. These findings are consistent with placental and fetal phenotypes reported in human MiP ^6^. In conformity, these morphological findings are consistent with previous evidence of impaired placental nutrient transport elicited by MiP. In a BALB/c murine model, PBA infection reduced placental mRNA expression of the cationic amino acid transporter *Cat1* and the large neutral amino acid transporter complex *Lat1/4f2hc* by approximately 50 –90%^31^. Similarly, studies of human placental malaria demonstrated reduced system A amino acid transport activity, particularly in placentas with intervillositis ^32^, and reduced GLUT1 expression at the basal membrane of the syncytiotrophoblast in placentas affected by malaria-associated intervillositis ^33^. Although nutrient transport was not directly assessed in the present study, these findings raise the possibility that reduced Lz area may coexist with impaired placental nutrient exchange during MiP, potentially contributing to adverse fetal outcomes.

VP analysis further revealed distinct changes in the organization of placental histological components, supporting differences in the duration and pathophysiology of these insults ^6,20,34^. In the Lz, LPS reduced the VP of IHM cytoplasm and, exclusively in placentas from female fetuses, the VP of IHM nuclei. TLR4 activation by LPS and the subsequent release of TNF-α, IL-1β, and IL-6 may contribute to local vascular alterations, increasing sinus spaces and consequently reducing the relative proportion of the IHM ^18,25^. Accordingly, the VP of sinus spaces was also increased in the LPS group, suggesting acute alterations in the organization of the maternal-fetal exchange compartment. In contrast, MiP increased the VP of fetal blood vessels in the Lz. This change may reflect vascular remodeling in response to endothelial activation and local inflammatory mediators, potentially representing a compensatory mechanism to preserve oxygen and nutrient supply to the conceptus ^28,35,36^. MiP also increased the VP of spongiotrophoblast nuclei in the Jz. Given that the spongiotrophoblast constitutes a major endocrine compartment of the murine placenta, producing hormones and regulatory factors involved in pregnancy ^37,38^, this finding may indicate cellular or metabolic adaptations in response to the more prolonged inflammatory environment associated with MiP.

Ly6G immunostaining revealed increased neutrophil density in both the Lz and Jz, consistent with enhanced neutrophil accumulation across different placental compartments.

Neutrophils are key components of the innate immune response and are rapidly recruited by chemokines and pro-inflammatory mediators, contributing to the control of infectious agents but also potentially amplifying inflammation and tissue injury ^15,18,39^. Although increased neutrophil density was observed in both models, the underlying inflammatory stimuli may differ. In the endotoxemia model, LPS strongly activates TLR4 signaling, triggering the rapid production of cytokines and chemokines that promote neutrophil recruitment ^15,18^. In MiP, the increased neutrophil density may instead be associated with the persistence of parasitized erythrocytes and parasite antigens in the placenta, sustaining innate immune activation ^6,13^. Supporting this possibility, a recent study from our group using the same MiP model reported increased placental *Cxcl1* expression in both sexes ^23^, which may contribute to neutrophil recruitment.

The two models also differed in neutrophil distribution, particularly in the Lz. In the LPS group, neutrophils were more prevalent in compartments associated with the maternal circulation. This pattern is consistent with previous findings from our group using the same model and gestational window, in which placental levels of IL-6 and Cxcl1, as well as Ccl2 at GD18.5, were increased, indicating a pro-inflammatory microenvironment that may favor immune cell recruitment and migration ^20^. In contrast, MiP was associated with a lower proportion of Ly6G ^+^ cells than LPS in sinus spaces and the IHM. These differences may reflect distinct recruitment and redistribution kinetics: LPS induces a rapid and intense inflammatory response within hours, whereas MiP sustains inflammatory stimuli over several days, allowing inflammation and tissue remodeling to progress ^6,13,15,34,39^.

In the Jz, both models also increased neutrophil density, with a more pronounced increase following LPS exposure. As in the Lz, neutrophils were predominantly distributed in compartments associated with sinus spaces. These findings indicate that increased neutrophil density occurs across placental regions, further support the maternal circulation as an important route of neutrophil recruitment during inflammation ^15,21^.

MHC class II immunostaining revealed an increased density of MHC II ^+^ cells in the Lz following both inflammatory insults, with a more pronounced increase in the MiP group. MHC class II molecules are expressed mainly by APCs, including macrophages, dendritic cells, and B lymphocytes, and play a central role in linking innate and adaptive immunity ^40–42^. In the endotoxemia model, LPS recognition by TLR4 triggers the production of pro-inflammatory mediators and innate immune activation, which may promote the recruitment and local accumulation of MHC II ^+^ cells ^18,24,25,34,39^. In MiP, the more pronounced increase may be associated with persistence of the inflammatory stimulus, favoring macrophage activation and recruitment, phagocytosis of infected erythrocytes, and amplification of local inflammation ^13,21^. The two models also differed in the distribution of MHC II ^+^ cells within the Lz. Compared with controls, LPS increased their proportion in sinus spaces and decreased it in fetal blood vessels, whereas MiP reduced their proportion in the IHM and fetal blood vessels. However, because the distribution of these cells across placental compartments remains poorly characterized and migration mechanisms were not evaluated in the present study, the processes underlying these changes remain uncertain.

In the Jz, the response differed between models: LPS did not alter MHC II ^+^ cell density compared with controls, whereas MiP increased their density. This pattern may indicate that the acute response to LPS is more localized to the Lz, the main maternal-fetal exchange region, while the more prolonged MiP promotes a broader inflammatory response involving both placental regions, potentially sustained by local production of inflammatory mediators ^6,16^. The distribution of MHC II ^+^ cells in the Jz also varied according to fetal sex.

Following LPS exposure, placentas from male fetuses showed a higher proportion of these cells in sinus spaces than those from the control and MiP groups. Conversely, following MiP, this proportion was lower in placentas from female fetuses than in controls. These findings suggest that fetal sex may influence the spatial distribution of MHC II ^+^ cells in the Jz in response to inflammatory insults, although the underlying mechanisms remain unclear.

Histopathological analysis showed that both models were associated with distinct patterns of structural and vascular placental alterations. Although some alterations also occurred in the control group, their distribution across placental regions differed among conditions, indicating different patterns of tissue involvement, as in previously demonstrated ^2,14,16,17,29,43^. Necrosis was one of the main findings. Its occurrence in the control group is consistent with the advanced gestational stage, as late gestation involves physiological inflammation and tissue remodeling in preparation for parturition ^44^. In the LPS and MiP groups, necrotic areas in the more internal regions of the placenta may reflect, respectively, acute exacerbation of the inflammatory environment ^18,25,34^ and persistence of the infectious stimulus and inflammatory response over several days ^6^.

Picrosirius Red staining showed increased collagen staining intensity in the decidua only after MiP. The absence of this change after LPS, in contrast to MiP, may reflect the longer duration of the inflammatory stimulus, which favors repair and remodeling of the decidual extracellular matrix in response to sustained tissue damage ^45,46^.

Fetal sex also influenced selected placental parameters. Control placentas from female fetuses had a higher volumetric proportion of interhemal membrane nuclei than those from male fetuses and exhibited sex-dependent differences in the distribution of MHC II ^+^ cells following inflammatory challenges. These findings are consistent with placental sexual dimorphism, encompassing morphological, functional, and molecular differences that may modulate responses to environmental challenges ^47,48^. They also align with our recent findings in the same model, although at a later point, placental *Cxcl1* and *Ccl2* mRNA expression increased in a sex-dependent manner 24 h after LPS exposure, in females and males, respectively ^23^. Together, these findings reinforce the importance of considering fetal sex as a biological variable in studies of placental pathophysiology.

Overall, our findings indicate that LPS-induced endotoxemia and MiP were associated with distinct structural, vascular, and immunological alterations, resulting in different placental phenotypes. This distinction was further supported by the multivariate analysis, which identified experimental condition as a significant source of variability among samples. The PCA distribution, together with the PERMANOVA results, indicates that experimental condition was significantly associated with multivariate placental variation. Although fetal sex influenced selected individual parameters, it did not significantly explain the overall multivariate placental profile.

This study has some limitations. Both models represent acute inflammatory responses, and investigating the same parameters in chronic models could provide further insight into how placental responses evolve according to the duration of inflammation. In addition, ultrastructural analyses could reveal subcellular alterations that were beyond the resolution of the methods used in this study.

In conclusion, LPS-induced endotoxemia and malaria in pregnancy (MiP) were associated with immune cell recruitment, remodeling of the maternal–fetal interface, and inflammatory, vascular, and degenerative histopathological alterations, although with distinct patterns of placental involvement. LPS induced acute inflammatory changes, characterized by increased maternal blood spaces and neutrophil recruitment in both placental zones, accompanied by increased MHC II ^+^ cells predominantly in the labyrinth, without significant changes in overall placental or zonal areas. In contrast, MiP was associated with reduced placental and labyrinthine size, alterations in vascular and endocrine compartments, increased decidual fibrosis, and immune-cell responses in both placental zones, indicating more extensive alterations in placental architecture and tissue composition. Histopathological lesions, including necrosis, tissue disorganization, hemorrhage, and vascular alterations, were observed across all experimental groups, including controls; however, their distribution and extent across placental regions varied according to the inflammatory condition. Collectively, these findings demonstrate that the nature and duration of the inflammatory insult are associated with distinct placental phenotypes, highlighting the differential effects of acute endotoxemia and MiP on placental histopathology, architecture, and immunological responses.

## ORCID

## Author Contributions

BGA contributed to data analysis and interpretation, data curation, preparation of figures and data visualization, and writing of the original manuscript draft. NISS and DSB contributed to data analysis. CBVA contributed to the study design, animal experimentation, and data analysis. KNF, AASP and TMOC contributed to animal experimentation and data acquisition.

TMOC also contributed to study supervision. EB contributed to study conception and design, supervision, interpretation of the results, and critical revision of the manuscript. All authors reviewed and approved the final version of the manuscript and accept responsibility for its content.

## Funding

EB is funded by CNPq:310489/2023-7/401189/2025-2 and, FAPEMIG: APQ-00099-24. BGA was funded by CAPES (finance code 001). TMOC is funded by CNPq: 309339-2023-5 and FAPERJ: CNE/E26/201.206/2021. Ministério da Ciência, Tecnologia, Inovações e Comunicações (MCTIC), Grant/Award Number: 01.20.0029.000462/20; Bill & Melinda Gates Foundation, Grant/Award Number: 05/2013 and OPP1107597. Funders had no role in experimental design, data acquisition, analysis, and interpretation, or in manuscript writing and conception. The corresponding authors had full access to all the data in the study and had final responsibility for the decision to submit for publication.

## Acknowledgments

The authors would like to thank all technical and institutional support that contributed to the development of this study.

## Disclosure of Interests

The authors declare that there are no conflicts of interest.

## Details of Ethics Approval

The experimental protocols were approved by the Animal Care Committee of the Health Sciences Center at the Federal University of Rio de Janeiro (CEUA protocol number: 128/22) and registered with the Brazilian National Council for the Control of Animal Experimentation (CONCEA). All procedures were conducted in accordance with the “Principles of Laboratory Animal Care” formulated by the National Society for Medical Research and the Guide for the Care and Use of Laboratory Animals of the U.S. National Academy of Sciences.

## Data Availability Statement

Summary data are presented within the figures and tables. The individual-level data supporting the findings of this study are available from the corresponding author upon reasonable request.

## Declaration of generative AI and AI-assisted technologies

During the preparation of this manuscript, the authors used ChatGPT (OpenAI) to assist with English translation from Portuguese, and Zotero (Corporation for Digital Scholarship) as a reference manager. AI was not used for ideation, data analysis, interpretation, generation of scientific conclusions or writing. The authors reviewed and edited all AI-assisted output and take full responsibility for the accuracy, scientific content, and final version of the manuscript.

## Materials and Methods

### Experimental design

The experimental protocols were approved by the Animal Care Committee of the Health Sciences Center at the Federal University of Rio de Janeiro (CEUA protocol number: 128/22) and registered with the Brazilian National Council for the Control of Animal Experimentation (CONCEA). All procedures were conducted in accordance with the “Principles of Laboratory Animal Care” formulated by the National Society for Medical Research and the Guide for the Care and Use of Laboratory Animals of the U.S. National Academy of Sciences.

Animal experiments were conducted as previously described with adaptations^6,20^. Virgin male and female C57BL/6 mice, 8 –10 weeks of age, were maintained under a 12/12-h light/dark cycle with *ad libitum* access to food and water. All females were subjected to a low dose hormonal ovarian stimulation protocol (eCG/PMSG followed by hCG) for estrous cycle sincronization ^49^. Mating was confirmed by the presence of a vaginal plug, and this time point was designated gestational day (GD) 0.5. For the endotoxemia model, pregnant dams were injected intraperitoneally with LPS (*Escherichia coli* O55:B5; Sigma; 150 μg/kg) at GD18.5, 4h before euthanasia (n=10), as previously described ^20^. For the MiP model, pregnant dams received an intraperitoneal injection of 5×10^5^ *PBA*-infected erythrocytes at GD13.5 (n=20) ^6,23^. Control groups received a single intraperitoneal injection of phosphate-buffered saline (PBS), at GD 18.5. To reduce animal use in accordance with the 3Rs principle of Reduction, a single PBS-treated control group (n=10) was shared between the LPS-induced endotoxemia and MiP models, following the rationale of using common control groups in multi-group experimental designs ^50^. The use of a shared control group is reported in accordance with ARRIVE 2.0 recommendations ^51^. All dams were euthanized at GD18.5 for sample collection.

### Placental collection and processing

Following euthanasia, placentas were collected and dissected. Fetal sex was determined by PCR amplification of the *Sry* gene ^23^. For the analyses, one placenta from a male fetus and one from a female fetus were selected from each dam/litter, prioritizing those with weights closest to the mean weight of the respective litter to control for within litter variations in placental size^52,53^. Placentas were bisected using the umbilical cord insertion as a reference, and half of each placental disc was fixed in 4% buffered paraformaldehyde (Sigma-Aldrich, Brazil), as previously described ^20,52,53^. After fixation, samples were processed for morphometric, histopathological, and immunohistochemical analyses.

### Placental area analysis

Histological images of three hematoxylin and eosin (H&E)-stained sections per placenta were acquired using a Carl Zeiss light microscope coupled to an Axiocam 105 color digital camera and ZEN 2 (blue edition) software. Images were acquired with a 4× objective in adjacent, partially overlapping fields and subsequently reconstructed into a single image of the placental section using the mosaic stitching tool in Fiji (ImageJ, version 1.54p; National Institutes of Health, Bethesda, MD, USA). After scale calibration, the total placental area, labyrinth zone (Lz) area, and junctional zone (Jz) area were manually delineated and measured ^6,20^. For each placenta, the value of each parameter corresponded to the mean of the three histological sections analyzed, and the results were expressed in mm^2^.

### Volumetric proportion analysis

The volumetric proportion (VP) of the histological components of the Lz and Jz was estimated by point counting, as previously described ^54,55^. In the Jz, the nuclei and cytoplasm of spongiotrophoblast and glycogen cells, as well as sinus space, were assessed. In the Lz, the nuclei and cytoplasm of the interhemal membrane (IHM), sinus space, and fetal blood vessels were evaluated. Five photomicrographs of each placental zone were randomly acquired from H&E-stained sections using a 20× objective, with no overlap between fields. A grid containing 200 equidistant points spaced 25 μm apart was overlaid on each image using Fiji (ImageJ, version 1.54p; National Institutes of Health, Bethesda, MD, USA), resulting in a total of 1,000 points analyzed per placental zone for each placenta. The VP of each histological component was calculated using the formula VP = (NP × 100)/1,000, where NP corresponds to the number of points coinciding with the histological component evaluated ^54^. Results were expressed as percentages.

### Immunohistochemistry

Immunohistochemistry was undertaken on 5-µm-thick placental sections. Following deparaffinization and rehydration, antigen retrieval was performed in Tris-EDTA buffer (pH 9.0) by heating for 30 min, followed by cooling at room temperature. Endogenous peroxidase activity was blocked using Peroxidase Block (Novolink ™ kit, Novocastra Laboratories Ltd., Newcastle, UK; RE7157), and nonspecific binding was blocked with 10% normal goat serum (KPL Normal Goat Serum, SeraCare, USA; N5560-0007). Sections were incubated overnight at 4 °C with primary antibodies against MHC class II (PA5-116876, Invitrogen; 1:500) to identify antigen-presenting cells (APCs), or Ly6G (MA5-51254, Invitrogen; 1:4000) to identify neutrophils. Subsequently, samples were incubated with Post Primary Block (Novolink ™ kit; RE7159), followed by the polymer detection system (Novolink ™ kit; RE7161). Immunoreactivity was visualized using 3,3′-diaminobenzidine (DAB; Novolink ™ kit; RE7162), and sections were counterstained with hematoxylin (Novolink ™ kit; RE7164), dehydrated, cleared, and mounted with ERV-MOUNT (E-61-05042). For negative controls, the primary antibody was replaced with PBS.

### Immunohistochemical analysis

Immunolabeled cells were quantified in photomicrographs of the Lz and Jz acquired using a Carl Zeiss light microscope coupled to an Axiocam 105 color digital camera and ZEN 2 (*blue edition*) software. For each placenta, five non-overlapping images of each zone were randomly acquired using a 20× objective. Images were analyzed using Fiji (ImageJ, version 1.54p; National Institutes of Health, Bethesda, MD, USA). All cells positive for the marker of interest were counted and classified according to their location.

In the Jz, cells were classified as intravascular when located within sinus space or as tissue-associated when present in the parenchyma. In the Lz, cells were classified as intravascular when located within maternal or fetal vascular spaces or as tissue-associated when present in the IHM.

The density of positive cells was calculated as the ratio of the total number of immunolabeled cells to the area of the analyzed field and expressed as cells/mm^2 56,57^. The relative distribution of immunolabeled cells within each compartment was determined as the ratio of the number of positive cells at the location of interest to the total number of positive cells in the respective field, multiplied by 100, to express the result as a percentage^58^. For each placenta and placental zone, the values obtained from the five images were used to calculate an individual mean, which was subsequently used for statistical analyses.

### Histopathological analysis

Histopathological analysis was performed in a blinded manner by two independent, previously trained evaluators using H&E-stained sections. Placental sections were evaluated for the presence of morphological alterations as previously described ^13-17^, considering their occurrence across the different placental zones (decidua, Jz and Lz). The presence or absence of each alteration was recorded for each placenta and used to determine its frequency according to experimental group and fetal sex. The frequencies of histopathological alterations were represented as heatmaps to compare lesion patterns among the experimental groups.

### Picrosirius Red staining

Placental and decidua collagen deposition was assessed by Picrosirius Red staining using the Picrosirius-Hematoxylin kit (Erviegas Química Fina e Plásticos Ltda., Indaiatuba, SP, Brazil) as a measure of fibrotic remodeling, according to the manufacturer’s recommendations, with adaptations. Following deparaffinization and rehydration, sections were incubated with Picrosirius Red for 1 h and 30 min and counterstained with Harris hematoxylin for 4 min. Slides were subsequently dehydrated, cleared, and mounted with ERV-MOUNT (E-61-05042). Collagen deposition was evaluated semiquantitatively based on the extent of the stained area and staining intensity, using an adaptation of the scoring system described by Ishak *et al*. for the murine placenta ^59^. The extent of staining was scored from 0 to 4 (0 = absent; 1 = up to 25%; 2 = up to 50%; 3 = up to 75%; 4 = up to 100%), whereas staining intensity was scored from 0 to 4 (0 = absent; 1 = weak; 2 = moderate; 3 = strong; 4 = very strong) [adapted from ^59,60^].

### Statistical analysis

Statistical analyses were performed using the mean value for each dam (litter), rather than individual fetuses; therefore, “n” represents the number of dams/litters ^20,52,53,61^. Data were assessed for the presence of outliers using the ROUT test and for normality using the Shapiro –Wilk test. When necessary, data were log-transformed to meet normality assumptions ^62–64^. Data presented in Figures 1–4, Tables 1–2, and Supplementary Table S1 were analyzed by two-way ANOVA, considering experimental condition (control, LPS, and MiP), fetal sex (female and male), and the interaction between these factors. In the absence of a significant interaction, Tukey’s post hoc test was used to compare experimental conditions with sexes combined, when the main effect of condition was significant. When a significant interaction was detected by ANOVA, Sidak’s post hoc test was used for selected comparisons: between experimental conditions within each sex, and between sexes within each condition. Histopathological findings (Figure 5) were expressed as frequencies and were not subjected to statistical analysis. Univariate analyses were performed using GraphPad Prism 8 (GraphPad Software, San Diego, CA, USA).

Principal Component Analysis (PCA, Figure 6) was performed using quantitative variables related to placental area, VP, immunohistochemistry, and Picrosirius Red staining. Prior to analysis, data were mean-centered and scaled to unit variance. Samples were projected onto the first two principal components (PC1 and PC2), and the contribution of the variables to each component was evaluated. The effects of experimental condition, fetal sex, and the interaction between these factors on the multivariate placental profile were assessed by permutational multivariate analysis of variance (PERMANOVA), using Euclidean distance and 999 permutations. Multivariate analyses were performed in RStudio using the FactoMineR, factoextra, vegan, ggplot2, and dplyr packages. Values of p<0.05 were considered statistically significant.

## Notes

### Competing Interest Statement

The authors have declared no competing interest.

