## Supplementary data for "Endotoxemia and malaria in pregnancy elicit distinct histopathological and inflammatory cell responses in the mouse placenta"

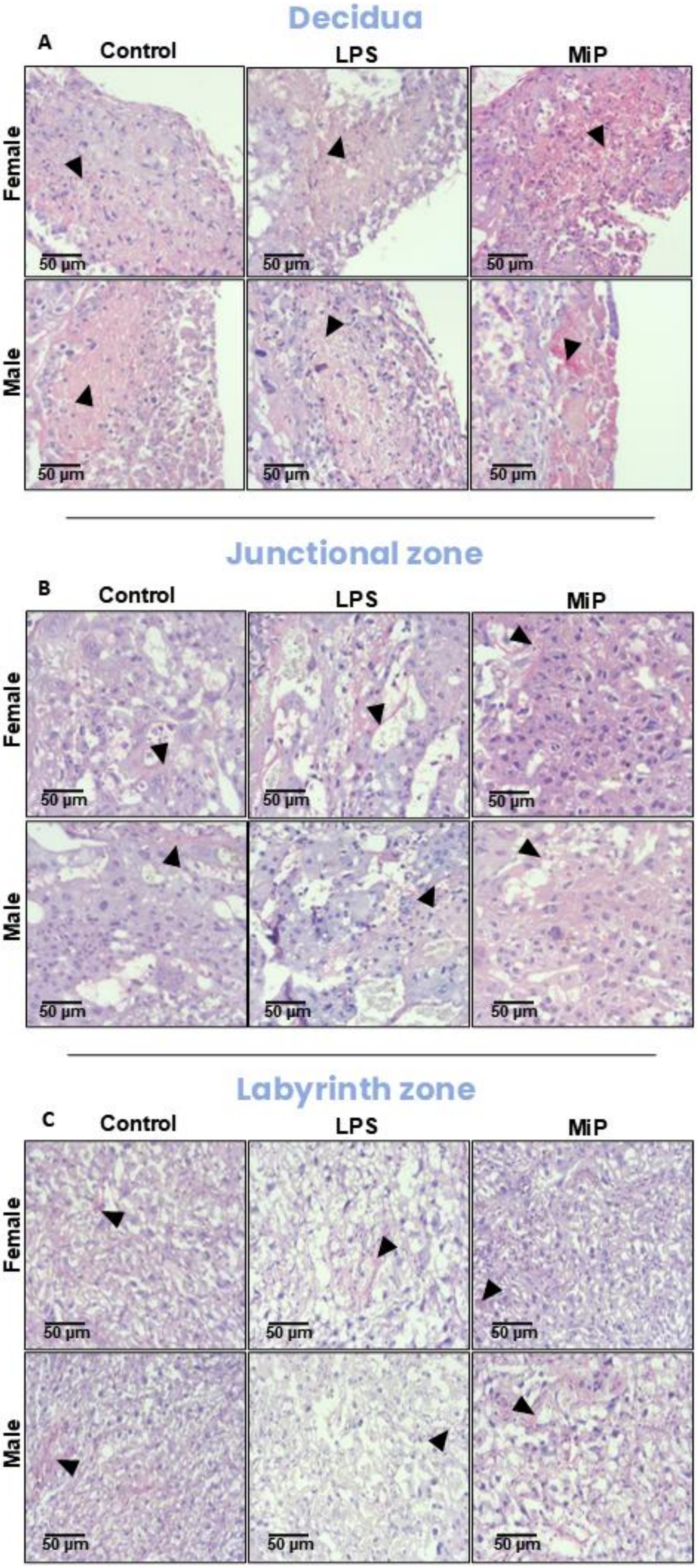



**Supplementary Figure S1. MiP increases collagen fiber staining intensity in the decidua, with no changes in the Jz or Lz.** (A) Representative photomicrographs of Picrosirius Red staining in the decidua, by fetal sex and experimental condition. (B) Representative photomicrographs of Picrosirius Red staining in the Jz by fetal sex and experimental condition. (C) Representative photomicrographs of Picrosirius Red staining in the Lz by fetal sex and experimental condition. Arrowheads indicate collagen fiber staining. Magnification: 10×. Quantification and statistical analysis (two-way ANOVA, followed by Tukey's test with sexes combined) are presented in Supplementary Table S1.

| Parameter | Placental zone | Female | | | Male | | |
| --- | --- | --- | --- | --- | --- | --- | --- |
| | | Control | LPS | MiP | Control | LPS | MiP |
| Intensity | **Dec** | **$1.6 \pm 0.2^{a}$** | **$1.4 \pm 0.3^{a}$** | **$2.0 \pm 0.2^{b}$** | **$1.3 \pm 0.1^{a}$** | **$1.3 \pm 0.2^{a}$** | **$1.9 \pm 0.3^{b}$** |
| | **Jz** | **$0.9 \pm 0.2^{a}$** | **$0.7 \pm 0.2^{a}$** | **$1.0 \pm 0.2^{a}$** | **$1.1 \pm 0.1^{a}$** | **$1.1 \pm 0.2^{a}$** | **$1.0 \pm 0.2^{a}$** |
| | **Lz** | **$1.1 \pm 0.2^{a}$** | **$0.7 \pm 0.2^{a}$** | **$1.3 \pm 0.3^{a}$** | **$0.9 \pm 0.2^{a}$** | **$0.9 \pm 0.2^{a}$** | **$0.9 \pm 0.2^{a}$** |
| Stained area | **Dec** | **$1.8 \pm 0.2^{a}$** | **$1.8 \pm 0.3^{a}$** | **$2.2 \pm 0.2^{a}$** | **$2.2 \pm 0.2^{a}$** | **$2.1 \pm 0.3^{a}$** | **$2.2 \pm 0.2^{a}$** |
| | **Jz** | **$0.9 \pm 0.2^{a}$** | **$0.8 \pm 0.2^{a}$** | **$1.3 \pm 0.3^{a}$** | **$1.3 \pm 0.2^{a}$** | **$1.1 \pm 0.2^{a}$** | **$1.5 \pm 0.3^{a}$** |
| | **Lz** | **$0.7 \pm 0.2^{a}$** | **$0.6 \pm 0.2^{a}$** | **$0.8 \pm 0.1^{a}$** | **$1.0 \pm 0.3^{a}$** | **$0.9 \pm 0.2^{a}$** | **$1.0 \pm 0.3^{a}$** |

**Supplementary Table S1. Collagen fiber staining intensity and area in the different placental zones.** Picrosirius Red staining area and intensity in the decidua, Jz, and Lz. $n = 10$ per group. Data were analyzed by two-way ANOVA (fetal sex × experimental condition) followed by Tukey's test (sexes combined) and are presented as mean ± standard error of the mean (SEM). Different letters indicate statistically significant differences among experimental conditions, and conditions sharing a letter do not differ ($p < 0.05$). Since no interaction was detected, comparisons were performed with placentas from female and male fetuses combined, and the same letters are therefore shown for both sexes. Analyses were not performed separately for each sex. Dec, decidua; Jz, junctional zone; Lz, labyrinth zone.
